# Single-base mapping of occupancy and cooperativity across plant transcription factor families using deaminase-based CAFE-seq

**DOI:** 10.64898/2026.12.27.776713

**Authors:** Lei Li, Guanyu Chen, Shanshan Yue, Zihui Zhang, Qian Xu, Xinhui Su, Yixin Zhang, Bo Wang, Lina Zou, Zhipeng Qu, Linhua Sun

**Affiliations:** College of Life Sciences, Nanjing Normal University, Nanjing 210023, China; State Key Laboratory of Wheat Improvement, Peking University Institute of Advanced Agricultural Sciences, Shandong Laboratory of Advanced Agricultural Sciences at Weifang, Shandong 261000, China; Key Laboratory of Herbage and Endemic Crop Biology, Ministry of Education, School of Life Sciences, Inner Mongolia University, Hohhot, Inner Mongolia 010070, China; Vazyme Biotech Co., Ltd., Nanjing, China

**Keywords:** Transcription factor, footprinting, cooperative binding, *cis*-regulatory grammar, Chromatin accessibility

## Abstract

The cooperative assembly of transcription factors (TFs) at *cis*-regulatory elements is central to plant growth, development, and adaptation to the environment. However, systematically mapping TF occupancy and their cooperative binding dynamics at single-base resolution across the entire genome remains a significant challenge. To address this, we developed “Chromatin Accessibility and Footprint Mapping by Enzymatic Deamination” (CAFE-seq), enabling detection of chromatin accessibility, TF footprint occupancy, and potential co-occupancy or cooperative binding patterns within endogenous open chromatin regions simultaneously. Using CAFE-seq, we identified 319,044 unique footprints in *Arabidopsis thaliana* seedlings, with the TCP family showing the highest binding frequency. CAFE-seq also effectively identified tissue-specific regulatory TFs across various tissues. Furthermore, we observed rapid responses and dynamic binding patterns of heat shock transcription factors (HSFs) under different heat-stress conditions. By integrating CAFE-seq time-series data with paired transcriptomic data, we identified key dynamic TF pairs with regulatory roles. Through *de novo* motif discovery, we identified 1,456 motifs, 510 of which correspond to known sequences, while the remainder may represent novel motifs. Finally, we extended CAFE-seq to major monocot crops, including maize, oats, and rice, demonstrating its broad potential for deciphering plant *cis*-regulatory grammar and advancing molecular crop breeding.

## Introduction

The dynamic binding of Transcription Factors (TFs) to chromatin regions constitutes the core molecular switch regulating gene transcription in eukaryotes. Within the cell nucleus, localized decondensation of chromatin provides physical access for TFs; only when *cis*-regulatory elements (CREs), such as promoters and enhancers, reside in open chromatin can the vast majority of TFs recognize and bind their specific DNA sequence motifs, thereby recruiting the transcriptional machinery to activate genes (1). TFs frequently engage in cooperative assembly and co-binding with other factors, a process that significantly enhances both targeting specificity and regulatory precision. For instance, in *Arabidopsis thaliana*, the phytochrome-interacting factor 4 (PIF4), upon binding to a G-box motif, can recruit the circadian-regulated cycling DOF factor 2 (CDF2) and enhance CDF2’s binding to adjacent motifs; thus, co-binding at the promoters of target genes such as *YUCCA8* (*YUC8*), these factors synergistically activate gene expression, thereby promoting hypocotyl elongation (2). During the transition to flowering, the Basic leucine zipper (bZIP) family member FLOWERING LOCUS D (FD) assembles with 14-3-3 proteins and the florigen FLOWERING LOCUS T (FT) to form the “florigen activation complex”, which precisely initiates plant flowering by enhancing chromatin binding and transcriptional activation activity (3). Although different cells within the same organism share an identical genome sequence, chromatin accessibility—driven by developmental programs and environmental signals such as light, temperature, and water—varies widely across tissues and physiological states (4). Plants dynamically remodel chromatin accessibility at CREs, thereby precisely coordinating the independent and cooperative binding of TFs to ultimately achieve spatiotemporal-specific gene expression.

ATAC-seq and DNase-seq are considered the gold standards for analyzing chromatin accessibility (5, 6). The Tn5 enzyme used in ATAC-seq has a large molecular weight (53.3 kDa) and requires dimerization to function. Although ATAC-seq can identify key motifs in open regions to some extent with the help of CNN methods (like ChromBPNet and scPrinter), this remains a predictive property that requires further validation (7, 8). In contrast, the earlier-developed DNase-seq, which uses DNase I, has a small molecular weight (31 kDa) and can achieve better footprinting, but the experiment requires concentration titration, which limits its widespread adoption (9, 10). Both ATAC-Seq and DNase-Seq rely on enzyme-mediated cleavage, which prevents synchronous detection of two or more TFs at the single-molecule level. GpC (e.g., M.CviPI) and CpG (e.g., M.SssI) methyltransferases paired with bisulfite sequencing have expanded single-molecule footprinting (SMF) to analyze multi-protein co-binding and regulatory heterogeneity (11, 12). This approach is constrained by the density of GpC/CpG sites, interference from endogenous cytosine methylation, and DNA degradation resulting from bisulfite treatment. In contrast, single-molecule chromatin fiber sequencing— exemplified by Fiber-seq—uses a non-specific adenine methyltransferase (such as Hia5) with long-read sequencing to simultaneously characterize chromatin accessibility, nucleosome positioning, and TF footprints at the single-molecule level and near-single-base resolution (13, 14). Subsequently, by integrating Fiber-seq with algorithmic models (such as FiberHMM), the spatial coordination among RNA polymerase pausing, nucleosome remodeling, and CREs was resolved at the single-molecule fiber level (15).

In our previous work on plant Fiber-seq, we initially found that Fiber-seq can identify average TF footprints across the whole genome. However, we have not demonstrated single-locus TF binding because Fiber-seq’s m6A-labeling signal is not preserved or amplified after PCR, and increased third-generation sequencing depth alone has not been shown sufficient. The DddA-derived cytosine base editor in the field of gene editing provides an opportunity to solve this problem by analyzing TF occupancy by footprinting. Deaminase-catalyzed cytosine deamination produces a uracil signal that PCR can stably convert into a thymine readout, so the signal can be amplified by PCR. During our plant-based technology development, several methods have been published in the biomedical field. Methods such as footprinting with deaminase (FOODIE), cytosine deaminase-based genomic footprinting assay by sequencing (cFOOT-seq), and accessible chromatin by cytosine editing site sequencing with ATAC-seq (ACCESS-ATAC)—which utilize deaminases like DddB, SsdAtox, or DddSs—enable high-throughput TF footprinting at single-base resolution (16–18). Deaminase-assisted single-molecule chromatin fiber sequencing (DAF-seq) uses SsDddA for single-molecule, long-read footprinting, supporting haplotype and single-cell profiling. Targeted deaminase-accessible chromatin sequencing (TDAC-seq) combines DddA11, targeted PCR, and long-read sequencing to resolve genetic perturbations at specific loci (19, 20). Another deaminase, CseDa01, also integrates nanopore sequencing to achieve comprehensive decoding of human TFs and DNA strand-specific binding (21). In summary, plants lack direct approaches for high-resolution, single-molecule analysis of chromatin accessibility, TF binding, and co-binding. New technologies are urgently needed to comprehensively characterize plant transcriptional regulation, investigate the mechanisms underlying genetic variation, move beyond conventional ChIP-based approaches by examining both individual TFs and the co-assembly of two or more TFs, and simultaneously analyze all plant TF families.

In this study, we developed “Chromatin Accessibility and Footprint Mapping by Enzymatic Deamination” (CAFE-seq), a method for mapping chromatin accessibility and TF footprints. This technique integrates Tn5 enrichment, editing by the double-strand-specific deaminase DddX, and a sequence-bias correction model, enabling the efficient identification of TF footprints and co-binding events while also capturing chromatin accessibility profiles. Using CAFE-seq, we clearly and accurately resolved TF footprints, confirming the regulatory roles of TFs such as TEOSINTE BRANCHED 1/CYCLOIDEA/PROLIFERATING CELL FACTOR (TCP) and PISTILLATA (PI) during development, as well as the dynamic behavior of heat shock transcription factors (HSFs) in response to heat stress. We also used CAFE-seq data for *de novo* motif discovery and TF co-binding analysis, and we successfully extended the method to crops such as maize, oat, and rice. These findings establish CAFE-seq as a powerful tool for gaining deeper insights into the mechanisms of transcriptional regulation in plants.

## Results

### Mapping TF occupancy by footprinting using CAFE-seq

To resolve TF binding footprints at single-base resolution in plant systems, we developed “Chromatin Accessibility and Footprint Mapping by Enzymatic Deamination” (CAFE-seq). First, nuclei are isolated from *Arabidopsis* and subjected to a Tn5-mediated transposition reaction, which cleaves open chromatin regions while simultaneously attaching indices to the ends of the DNA fragments. Subsequently, the double-strand-specific deaminase is introduced into the nucleus, converting cytosines—specifically those in open chromatin regions not occupied by TFs—into uracils. After the deamination reaction terminates, the open chromatin fragments are amplified to construct sequencing libraries; during this process, uracils are converted to thymines. This approach yields both the genomic coordinates of open chromatin regions and the associated mutation data. Open chromatin regions generally exhibit high rates of C-to-T (or G-to-A) transitions; however, specific sites within these regions that show lower C/G-to-T/A conversion rates are identified as TF footprints. Since a single open chromatin region is often occupied by multiple TFs (22), CAFE-seq enables the detailed resolution of footprint signals and their dynamic changes at individual potential binding sites (Fig. 1a).

**Fig. 1.**
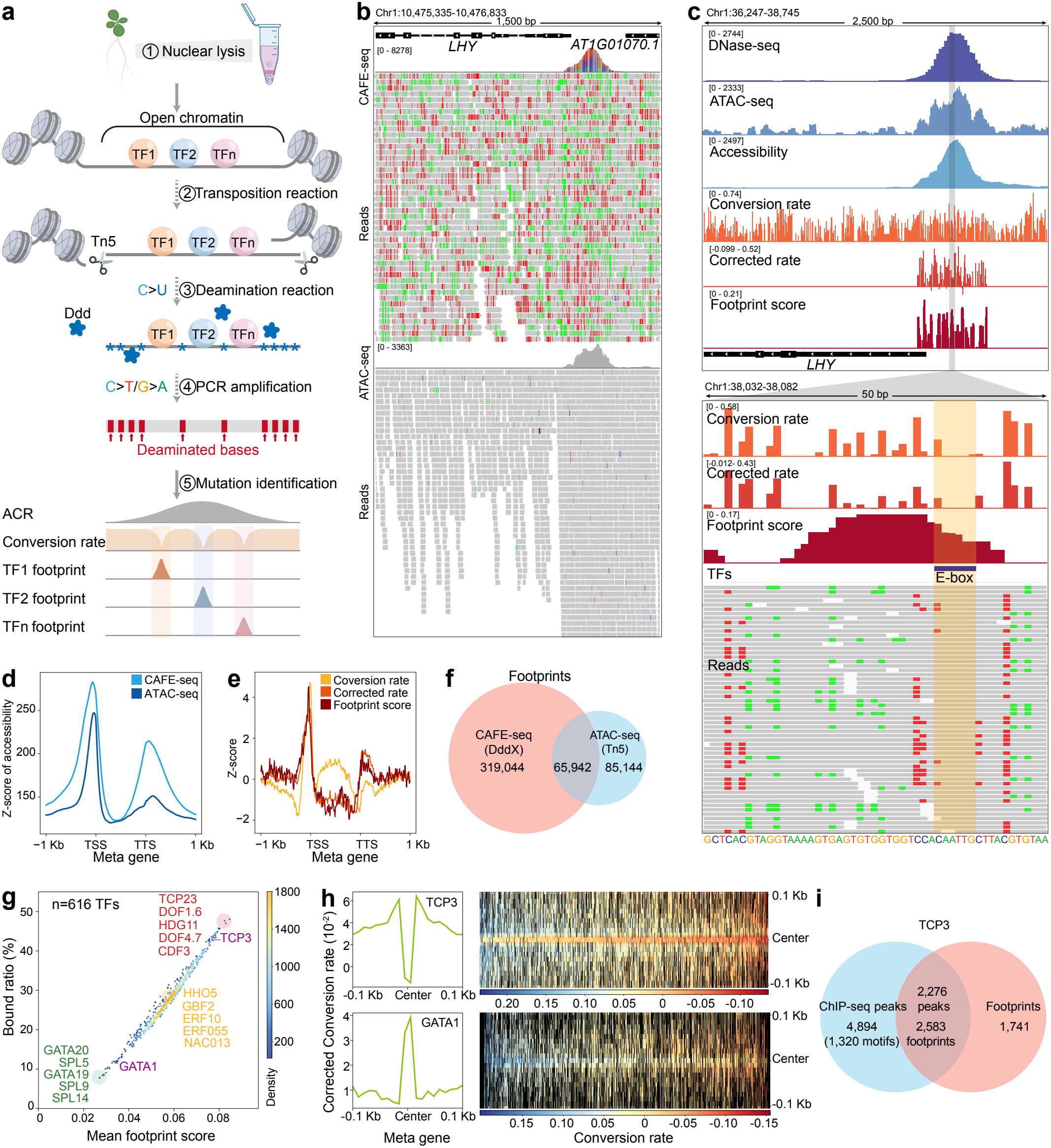
Detection of open chromatin regions and transcription factor (TF) occupancy using Chromatin Accessibility and Footprint Mapping by Enzymatic Deamination (CAFE-seq). (a) Schematic workflow of CAFE-seq. Following cell nucleus lysis, a Tn5-mediated transposition reaction is performed, followed by a deamination reaction using the deaminase DddX, which converts cytosine (C) to uracil (U). During subsequent PCR amplification, these U bases are converted to thymine (T). Sequencing data are then analyzed to identify mutated C and G bases; while open chromatin regions generally exhibit high mutation signals, regions with a localized dip in mutation rates correspond to TF footprints. (b) Comparison of DNA read profiles with and without DddX treatment. (c) Multi-omics profile at the *LHY* locus, displaying data from DNase-seq, ATAC-seq, and CAFE-seq—including accessibility, conversion rate, corrected conversion rate, footprint score, and motif. Red (C-to-T) and green (G-to-A) mutations are visible on the raw sequencing reads. The magnified region is highlighted in gray. “CAFE-seq (coverage)” represents the read coverage from CAFE-seq data; “conversion rate” denotes the proportion of mutated bases at each position; “corrected conversion rate” refers to the conversion rate after adjusting for deaminase sequence bias; and “footprint score” is a derived, intuitive positive value based on the corrected conversion rate. (d) Metagene plot showing the distribution patterns of ATAC-seq and CAFE-seq signals across genes. (e) Metagene plot showing the distribution of CAFE-seq conversion rates, corrected conversion rates, and footprint scores across genes. (f) Venn diagram comparing the number of footprints detected by CAFE-seq versus ATAC-seq. (g) Enrichment analysis of TFs categorized by their footprint scores and binding proportions. (h) Meta-gene plots and heatmaps showing the binding of TCP3 and GATA1 in *Arabidopsis* seedlings. (i) Differences in the number of TCP3 binding sites detected by ChIP-seq versus CAFE-seq.

We tested the effect of varying DddX concentrations on the DNA mutation rate in open regions. We observed that at concentrations of 30 μg/ml and 40 μg/ml, the mutation rate in these open regions reached a threshold, with no further increase (Fig. 1b; Supplementary Fig. 1a). Therefore, we selected 30 μg/ml—which offers a better balance of performance and cost—for subsequent experiments (Supplementary Fig. 1b). Although DddX exhibits strong substrate adaptability and broad sequence-context coverage for dsDNA, baseline variations can persist in actual sequencing signals, potentially interfering with the identification of true accessibility and footprinting signals (8, 23). We use a convolutional neural network (CNN) to learn local sequence patterns and correct for enzyme sequence preferences, reducing enzymatic bias and improving footprint identification. (Supplementary Fig. 1c). Compared to the FootTrack method used in cFOOT for bias correction, our approach demonstrates superior capability in correcting for such preferences (17) (Supplementary Fig. 1d, e).

We conducted experiments using 7-day-old *Arabidopsis* seedlings, with two biological replicates (Supplementary Fig. 1f, g, h). *LATE ELONGATED HYPOCOTYL* (*LHY)* is a core gene in the regulation of circadian rhythms(24); in its promoter region, the open chromatin regions detected by CAFE-seq align with those identified by DNase-seq and ATAC-seq. Furthermore, by incorporating the deamination conversion rate—refined through CNN—we observe a distinct “dip” (a reduction in mutation frequency). When this signal is transformed into a positive value, it yields a “footprint score” that provides a clearer visualization. At these sites of reduced mutation frequency, C-to-T and G-to-A mutations are notably less frequent than in surrounding regions; E-box binding sites are also observed here (Fig. 1c). Results at the *PHYTOCHROME-INTERACTING FACTOR 3 (PIF3)* locus further demonstrate that, in addition to providing information on chromatin accessibility, CAFE-seq can be used to identify potential TF footprints (Supplementary Fig. 2a).

Further genome-wide statistical analysis revealed that the distribution of open chromatin regions and their associated mutation rates closely resemble the patterns observed in ATAC-seq data (Fig. 1d, e). CAFE-seq and ATAC-seq detected a subset of the same TF footprints, which to some extent validates the reliability of footprint identification by CAFE-seq. Moreover, CAFE-seq identified 319,044 unique footprints not detected by ATAC-seq, suggesting a higher sensitivity for footprint detection (Fig. 1f; Supplementary Fig. 2b, c). At this developmental stage, the TF with the highest DNA-binding frequency is TCP23—a member of the TCP family involved in regulating flowering time and plant growth and development—which aligns with the developmental requirements of *Arabidopsis* seedlings (25) (Fig. 1g). Another member of the TCP family, TCP3, also plays a crucial role during the seedling stage by coordinating the maintenance of the shoot apical meristem with leaf cell differentiation; consistent with this, TCP3 exhibits frequent DNA interactions (26). In contrast, GATA transcription factor 1 (GATA1)—a factor associated with circadian regulation—shows no DNA binding (27) (Fig. 1h). Finally, we searched for TCP motifs based on the CAFE-seq data; comparison with TCP3 chromatin immunoprecipitation sequencing (ChIP-seq) data revealed an overlap of 2,276 peaks and 2,583 footprints. However, only 1,320 TCP3 motifs are present within the regions uniquely identified by ChIP (Fig. 1i).

In summary, CAFE-seq robustly captures open chromatin regions and TF occupancy at single-base resolution; the observed footprint signals align with established evidence of binding, providing a reliable methodological foundation.

### Investigating binding dynamics across TF families in multiple tissues

To evaluate the sensitivity of CAFE-seq in detecting TF binding and to dissect the differences in TF-mediated regulation across various tissues and developmental stages, we sampled *Arabidopsis* tissues at different developmental stages. We collected seven types of tissues— shoot, root, cauline leaf, rosette leaf, immature bud, bud, and silique—and found that the chromatin accessibility patterns and base conversion signatures were similar across these tissues (Fig. 2a, b, c; Supplementary Fig. 3, 4, 5). Principal component analysis (PCA) of the footprint score matrices from all 14 samples demonstrated high reproducibility (Fig. 2d). While certain open chromatin regions and TF binding sites were shared across different tissues, others were tissue-specific (Fig. 2e). This aligns with findings from cross-tissue accessibility profiling in plants such as *Arabidopsis*, maize, rice, soybean, and cotton, which indicate that CRE accessibility shows both conservation and tissue specificity, thereby driving divergence in transcriptional regulation across tissues (28–32).

**Fig. 2.**
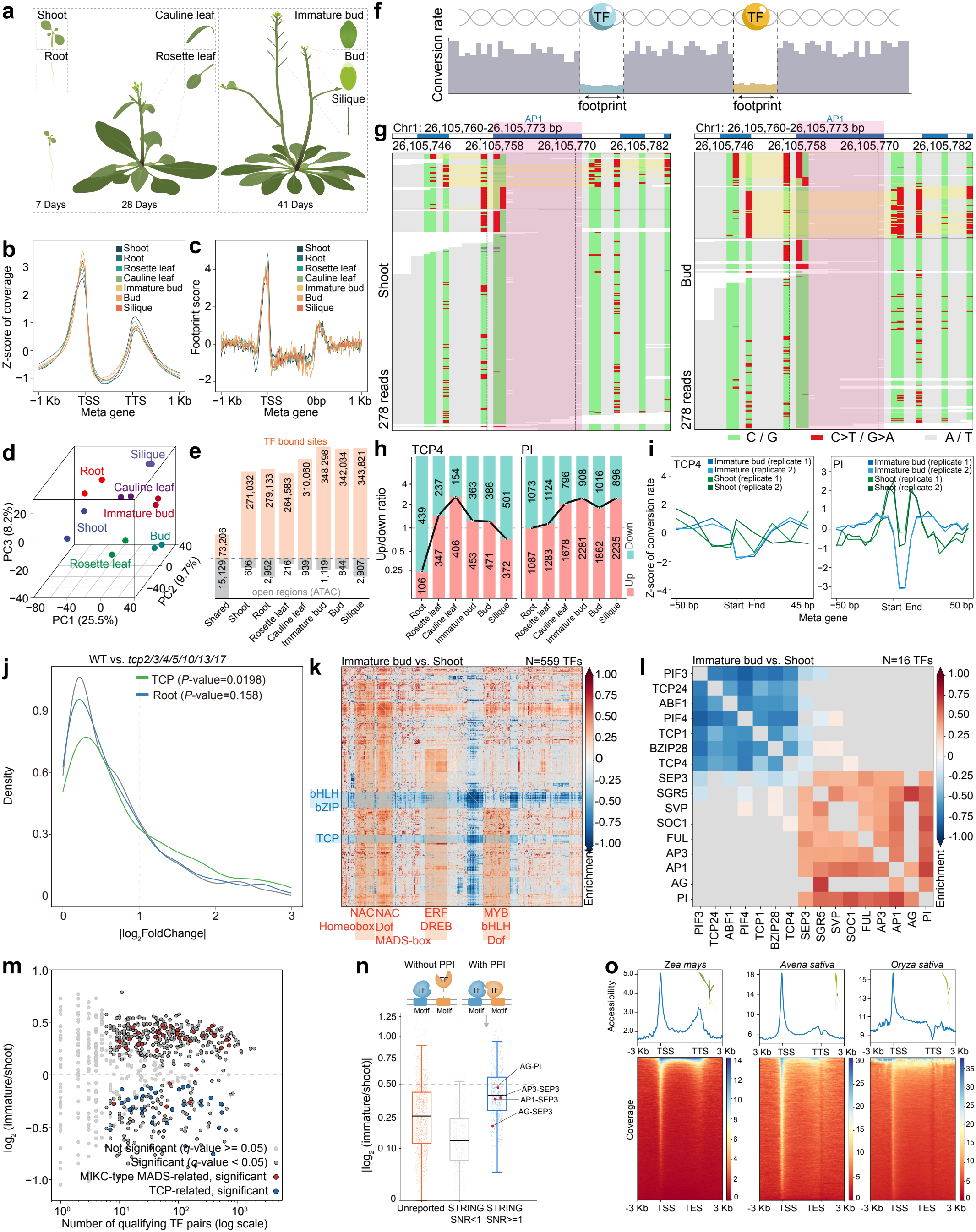
Differential TF binding across multiple tissues in *Arabidopsis*. (a) Schematic diagram of tissue sampling in *Arabidopsis.* Shoots and roots were sampled at 7 days of growth; cauline leaves and rosette leaves at 28 days; and immature buds, buds, and siliques at 41 days. (b) Metagene plots showing the coverage distribution patterns of CAFE-seq data across the seven tissues. (c) Metagene plots showing the distribution patterns of footprint scores across the seven tissues. (d) Principal component analysis (PCA) of footprint scores across the seven tissues. (e) Bar charts showing the number of shared and tissue-specific TF binding sites and ATAC-seq open chromatin regions across the seven tissues. (f) Model diagram of TF binding to chromatin. (g) FootCharter plot displaying mutations in raw reads at the *ARGONAUTE 7 (AGO7)* locus. Gray indicates read coverage; green represents C/G bases; red indicates mutated C/G bases; yellow denotes footprint regions; and red highlights indicate regions with potential APETALA1 (AP1) binding. (h) Number and proportion of up- or down-regulated footprint scores for TCP4 and PI across different tissues. (i) Genome-wide distribution of footprint scores for TCP4 and PI in immature buds and shoots. (j) Transcriptional changes of TCP-related TFs in *tcp2/3/4/5/10/13/17* mutants. (k) Enrichment and clustering of footprint score differences for TF pairs located within 200 bp of each other in immature buds and shoots. TFs enriched in immature buds are highlighted in red (with their respective TF families labeled), while those enriched in shoots are highlighted in blue (with their respective TF families labeled). (l) Enrichment and clustering of footprint score differences for previously reported TF pairs located within 200 bp of each other in immature buds and shoots. (m) The number and fold-change of differences in footprint scores between immature buds and shoots for TF pairs involving the MIKC_MADS and TCP families. (n) Fold-change of differences in footprint scores between immature buds and shoots for TF pairs with and without protein-protein interactions. (o) Coverage distribution patterns obtained via CAFE-seq in maize, oat, and rice, along with their corresponding heatmaps.

We observed differences in the patterns of TF binding and the number of TF binding sites within open chromatin regions across various tissues (Fig. 2f). To further illustrate these inter-tissue differences, we selected the *ARGONAUTE 7 (AGO7)* gene to show TF-binding characteristics across tissues. *AGO7* is involved in the transition between vegetative growth stages (33), leaf morphogenesis (34), and the regulation of lateral root development (35). Previous studies have shown that the TCP family can bind to the promoter region of *AGO7*. CAFE-seq analysis also detected binding footprints of the TCP family in this region, with a notably higher number of footprints in shoots compared to buds (Supplementary Fig. 6a). We also identified APETALA1 (AP1) binding footprints within the *AGO7* promoter region. Given that AP1 regulates the initiation of floral development and the establishment of floral organ identity, this suggests that AP1 may be involved in the *AGO7*-mediated transition during vegetative growth (36) (Supplementary Fig. 6a). To resolve the heterogeneity of TF binding at single-molecule resolution, we used FootCharter to visualize and cluster base conversion signals from individual reads mapped to AP1 binding sites. The results show an enrichment of base conversion signals surrounding the AP1 binding sites, whereas the sites themselves exhibit fewer such signals—a pattern indicative of protein-mediated protection. Furthermore, the number of AP1 binding events is higher in buds than in shoots, suggesting that AP1 plays a more critical regulatory role during floral development (Fig. 2g). Similarly, we also observed potential cooperative binding by PI in the promoter region of the *FD* gene (Supplementary Fig. 6b, c).

To gain a deeper understanding of how differences in TF binding are involved in tissue specification, it is necessary to further characterize tissue heterogeneity in TF binding. Studies have found that TCP4 is involved in the establishment of leaf morphology (37), while PI is involved in the functional maintenance of petals and stamens (38); ARABIDOPSIS THALIANA HOMEOBOX 13 (ATHB-13) is involved in vegetative growth and reproduction (39), AP1 is involved in the differentiation of sepals and petals (36), and LEAFY COTYLEDON 2 (LEC2) regulates embryonic development and seed maturation (40). Consistent with their functions, TCP4 shows the highest binding proportion in cauline and rosette leaves; PI and AP1 binding increases during floral development; ATHB-13 binds across all developmental stages; and LEC2 binding gradually rises during the reproductive phase. These findings suggest that different TFs exert varying degrees of dominance across different tissues (Fig. 2h, i; Supplementary Fig. 7a). Based on this, we analyzed the TFs with the highest binding levels in each tissue. The results reveal an enrichment of homeodomain-leucine zipper (HD-ZIP), R2R3-MYB, WRKY, and type-B *Arabidopsis* response regulator (ARR-B) families in roots; MADS-box, LEAFY (LFY), and DNA binding with one finger (Dof) families in flower-related tissues; and R2R3-MYB, B3, and MADS-box families in siliques (Supplementary Fig. 7b-e).

We further validated these findings using *tcp2/3/4/5/10/13/17* mutants (41); the expression of genes associated with TCP showed greater fluctuations in the mutants, indicating that these genes are more strongly influenced by the TCP regulatory network. This aligns with the TF binding data captured by CAFE-seq, providing robust support for the identification of high-confidence TCP regulatory targets (Fig. 2j). Furthermore, we examined the relationship between TF binding and gene transcription levels. Consistent with the complex nature of transcriptional regulation prevalent in eukaryotes, variations in chromatin accessibility and TF binding across different tissues do not exhibit a strict, one-to-one correspondence with transcription levels (29). However, for some sites, the binding of TFs and the associated gene expression exhibit consistent tissue preferences; for instance, several members of the TCP family (TCP2, TCP4, TCP13, TCP16, TCP19, and TCP23) show both high chromatin accessibility and high expression levels in the root, whereas TGA3—a member of the bZIP family—displays both low accessibility and low transcriptional activity (Supplementary Fig. 7f-i). To further elucidate the biological processes regulated by TF binding in different tissues, we performed gene ontology enrichment analysis on target genes associated with tissue-specific footprints. In vegetative tissues—specifically shoots and leaves—we observed significant enrichment for pathways related to “shoot system morphogenesis” and “root meristem growth.” In reproductive tissues—namely, immature buds and siliques—we found significant enrichment for “flower development” and “seed morphogenesis” (Supplementary Fig. 7j).

These results demonstrate that CAFE-seq can effectively resolve tissue-specific TF occupancy, with the captured signals reflecting regulatory differentiation and functional enrichment consistent with the developmental context.

### Combinatorial regulation by TFs

In living organisms, TFs typically do not function in isolation; instead, they act synergistically through combinatorial regulation, enabling specific gene expression and tissue differentiation (42). We conducted statistical and enrichment analyses of TF pairs with binding footprints located within 200 bp of each other in both immature buds and shoots. The results indicate that TF families associated with floral organ differentiation—such as homeobox, MADS-box, and NAC—are enriched in immature buds, whereas TF families linked to leaf morphogenesis, including TCP and basic helix-loop-helix (bHLH), are enriched in above-ground tissues (Fig. 2k). Furthermore, we validated our findings using previously published TF pairs; TFs related to floral development were found to be more highly enriched in immature buds, while those associated with leaf development were more enriched in above-ground tissues (Fig. 2l). Notably, the MIKC-type MADS family—a classic subfamily of floral development regulators (43)— showed particularly strong enrichment in immature buds (Fig. 2m). In addition, to investigate whether TFs with protein-protein interactions exhibit greater tissue specificity, we mapped the TFs identified by CAFE-seq to the STRING database to retrieve interacting TF pairs. We found that TF pairs with known interactions displayed more pronounced differences across tissues (Fig. 2n). CAFE-seq has been applied to various species, including maize, oat, and rice; it offers a robust technical framework for analyzing TF binding characteristics and regulatory mechanisms in a broader range of species (Fig. 2o).

### The binding and synergistic patterns of TFs related to heat-stress-induced expression remodeling

To investigate the response mechanisms of TFs to heat stress, we subjected *Arabidopsis* plants to heat stress at 37 °C for varying durations (30 min, 6 h, and 12 h). Using the CAFE-seq system, we mapped the dynamics of chromatin accessibility and TF footprints throughout the heat-response process (Fig. 3a; Supplementary Fig. 8). Our results reveal distinct chromatin accessibility profiles and TF footprints at each time point following heat treatment, with the highest abundance of unique TF binding events observed at the 6-hour mark (Fig. 3b). We specifically examined the responses of canonical HSFs, including class A HSFs (HSFA1A, HSFA1B, and HSFA2 (44))—which drive the initiation of the heat response—as well as class B HSFs (HSFB2A and HSFB1 (45)), which are involved in transcriptional repression. The results show that the TF binding rate increased in all cases following heat-shock induction, reaching a peak after 12 hours of heat shock (Fig. 3c; Supplementary Fig. 9a, b). Furthermore, motif enrichment analysis of the differential footprints identified at various time points following heat shock treatment reveals that the HSF family exhibits distinct response characteristics (Supplementary Fig. 9c-e).

**Fig. 3.**
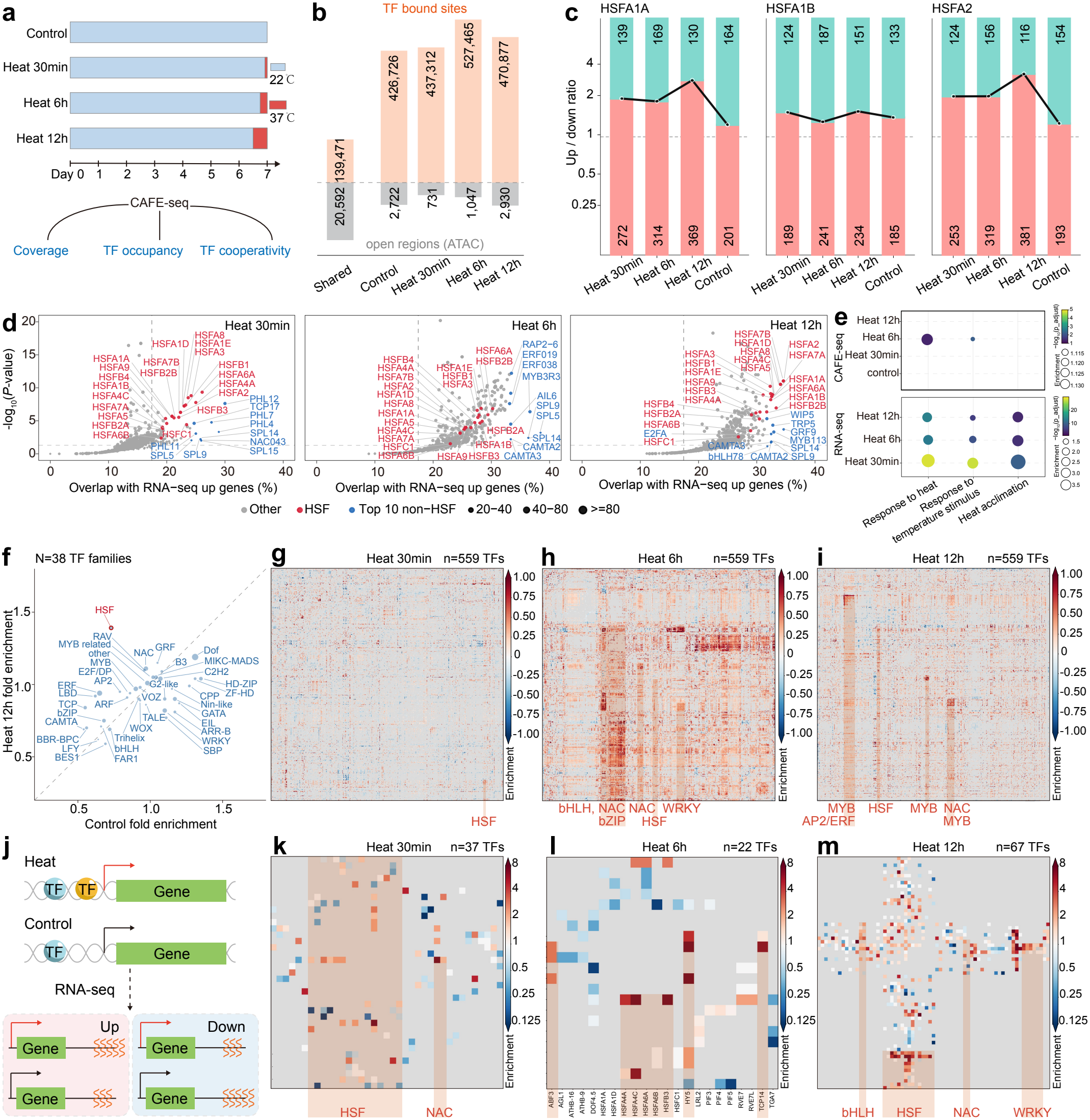
Description of HSF-mediated transcriptional regulation of the heat-stress response by CAFE-seq. (a) Experimental design for heat-shock stress, with treatments applied for the final 30 min, 6 h, and 12 h of the culture period. CAFE-seq data were used to analyze multidimensional information, including chromatin accessibility, TF binding sites, and cooperative TF binding. (b) Number of shared and unique TF binding sites and ATAC-seq accessible regions across different stress treatment samples. (c) Number and proportion of up- or down-regulated footprint scores for the Heat Shock Transcription Factors (HSF) family HSFA1A, HSFA1B, and HSFA2 following various heat-shock treatments. (d) Following various heat-shock treatments, TFs are enriched, and their expression is upregulated in tandem with the upregulation of TF-associated genes. (e) Functional enrichment of genes associated with unique TFs, along with the expression changes of these genes, following different heat-shock treatments. (f) Differential enrichment of TF families following 12 h of heat shock. (g-i) Enrichment and clustering of footprint score differences for TF pairs located within 200 bp of each other after (g) 30 min, (h) 6 h, and (i) 12 h of heat shock. The HSF family is highlighted in red; in (h), up-regulated TF families are also highlighted in red. (j) Schematic diagram of transcriptional differences between TF pairs. (k-m) Transcriptional differences between TF pairs following 30 min (k), 6 h (l), and 12 h (m) of heat-shock treatment.

An integrated analysis of TF-related gene expression levels reveals that the proportion of HSF family members increases as gene transcription levels rise, suggesting that the HSF family significantly enhances gene transcription and drives the plant’s heat stress response (Fig. 3d). It has been previously reported that PIF4 promotes the expression of the *HEAT SHOCK FACTOR A2 (HSFA2)* gene, thereby enhancing thermotolerance in *Arabidopsis* (46). Furthermore, our time-course data indicate that as heat stress duration increases, chromatin binding of both HSFA2 and PIF4 intensifies, accompanied by an upregulation in transcription levels (Supplementary Fig. 9f, g). Functional enrichment analysis of genes associated with TFs specific to each heat-shock duration—combined with RNA-seq expression data—revealed that pathways such as “response to heat” and “response to temperature stimulus” were significantly enriched after 6 hours of heat shock; however, the expression of relevant genes could be detected at all time points. This may be due to functional redundancy among members of the TF family, where other members are capable of performing similar functions (47) (Fig. 3e).

Consistent with previous reports on HSFs (48), our TF enrichment analysis confirms that the HSF family plays a crucial role in the response to heat stress (Fig. 3f; Supplementary Fig. 9h, i).We further investigated the response of cooperative TF binding to heat stress. At 30 minutes of heat stress, there was virtually no response in terms of cooperative TF binding. By 6 hours of heat stress, TF families typically associated with stress and development—such as bHLH, NAC, bZIP, and WRKY—exhibited the most robust responses (49–52). At 12 hours of heat stress, MYB, APETALA2/ethylene response factor (AP2/ERF), HSF, and NAC were found to be collectively involved in the regulation of stress responses (48, 51, 53, 54) (Fig. 3g-i). TFs also work cooperatively to regulate the heat shock response (Supplementary Fig. 10a). To more intuitively observe changes in the cooperative binding of HSFs, we selected the previously reported heat shock-responsive gene *CHAPERONIN 10 (CPN10)* (55). Two HSFs bind simultaneously to the promoter region of *CPN10*, and their binding exhibits an antagonistic relationship (Supplementary Fig. 10b). Examination of the raw read profiles further reveals an increase in the binding of the first HSF after 12 hours of heat shock (Supplementary Fig. 10c). Heat treatment may not only reshape the occupancy patterns of TF combinations but also influence the activation or repression of transcription (Fig. 3j). The results show that, at 30 minutes, transcription associated with HSFs begins to be upregulated, with this upregulation persisting at 6 and 12 hours. The regulatory function of HSFs may be dependent on the specific combinations in which they participate (Fig. 3k–m).

In summary, CAFE-seq can resolve how plants achieve specific transcriptional responses to environmental stimuli by reshaping the occupancy patterns of TF combinations.

### CAFE-seq data enable high-resolution *de novo* discovery of motifs and motif pairs

With its high-resolution footprint-capturing capability, CAFE-seq data not only reveal a large number of TF-binding footprints but also facilitate *cis*-regulatory motif discovery. Leveraging data from 12 samples, we identified a comprehensive set of TF-binding regions, laying the groundwork for the systematic discovery of plant TF motifs and the construction of a motif resource library. By analyzing CAFE-seq footprint regions across various k-mer lengths and using clustering-based modeling, we generated a large-scale collection of *de novo* motifs; after removing redundancies, we identified 1,397 distinct motifs (Fig. 4a). Comparisons against the JASPAR database revealed that 510 of these resemble known motifs, while the remainder represent potential novel motifs—offering a rich resource for uncovering previously unknown TF-binding characteristics (Fig. 4b, c; Supplementary Fig. 11a).

**Fig. 4.**
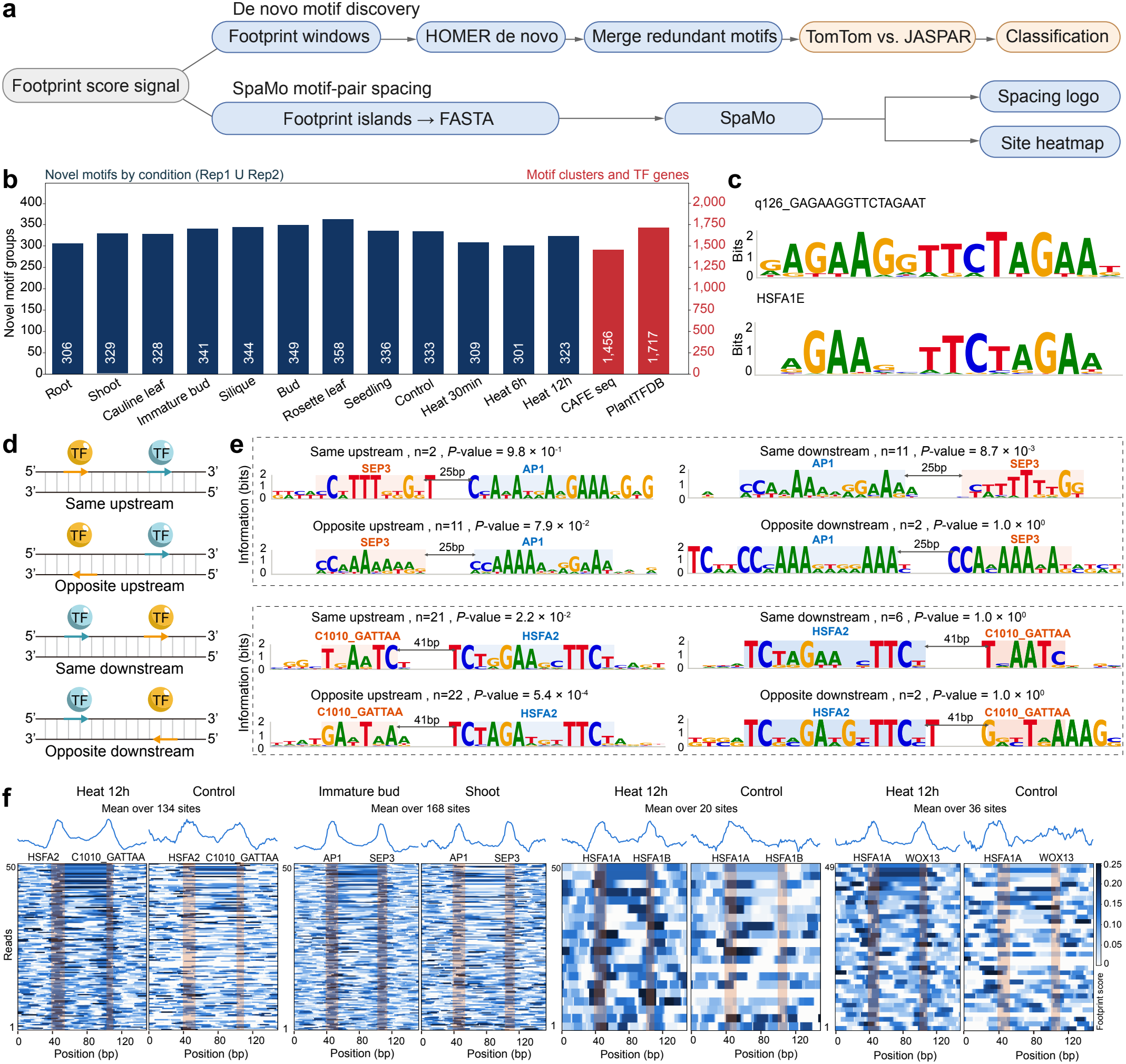
*De novo* motif discovery and analysis of TF regulatory grammar. (a) Bioinformatics workflow for *de novo* motif discovery and the analysis of *cis*-regulatory grammar for TF pairs using CAFE-seq data. (b) Bar chart showing the number of *de novo* motifs identified across all 24 samples, along with the final total count. (c) Visualization and comparison of a *de novo* motif with the HSFA1E motif from the JASPAR database. (d) Schematic diagram of *cis*-regulatory grammar for s. (e) Examples of *cis*-regulatory grammar for TF pairs, illustrated using the known TF pair SEP3-AP1, which exhibits various configurations: upstream or downstream on the same strand, and upstream or downstream on the opposite strand. A similar range of *cis*-regulatory configurations is also observed for the pair consisting of the unknown motif C010_GATTAA and the known motif HSFA2. (f) Heatmaps illustrating the differential binding of AP1-SEP3 in immature buds versus shoots, as well as the differential binding of HSFA2-C010_GATTAA following 12 hours of heat stress.

Further analysis of the *cis*-regulatory syntax of cooperative binding sites reveals that co-binding motif pairs exhibit diverse organizational configurations in terms of their relative strand orientation (same strand or reverse-complementary strand) and relative positioning (5’ upstream or 3’ downstream) (Fig. 4d). This phenomenon is observed both in known motifs cataloged in the JASPAR database and in previously unrecorded, novel motifs—for instance, the SEP3-AP1 and HSFA2-CCTCACTC pairs (Fig. 4e). Such variations in orientation and positioning reflect the diversity of *cis*-regulatory syntax and may be linked to the spatial arrangement of TF complexes. Furthermore, motif co-binding varies across tissues and shows differential responses to heat stress; for example, SEP3-AP1 binding levels are higher in immature buds than in other shoots, whereas HSFA2-GATTAA co-binding increases after a 12-hour heat-shock treatment (Fig. 4f). The cooperative changes in TF pairs captured by CAFE-seq provide compelling evidence for the future identification of functional *cis*-regulatory modules.

## Discussion

In this study, we developed CAFE-seq by integrating the Tn5 transposase with the dsDNA deaminase, enabling the resolution of TF footprints within open chromatin regions at single-base resolution. Using CAFE-seq, we identified the TCP family—a group of TFs crucial for plant growth and development—and key regulatory TF families specific to various tissues. We also characterized the dynamic responses of the HSF family to heat stress. We further identified the dynamic binding patterns of individual HSFs and their co-binding TFs during the high-temperature response. Beyond binding, we integrated transcriptomic data to identify key TFs that may play critical regulatory roles in gene expression. Given the abundance of TF-binding sites in these samples, we performed *de novo* motif discovery, uncovering numerous potential novel motifs alongside known ones. We also deciphered the *cis*-regulatory grammar governing TF co-binding, revealing its significant role in multi-tissue development and heat-stress responses. Finally, the successful application of CAFE-seq to major crops, including maize, oat, and rice, demonstrates its broad applicability and potential value in complex crop genomes, whether for gene expression regulation, digital twins, or the analysis, mining, and dissection of genetic variation.

The dynamic interaction between TFs and chromatin is a crucial prerequisite for shaping chromatin accessibility and regulating gene expression. On the one hand, pioneer TFs can recognize DNA wrapped around nucleosomes. By directly perturbing chromatin structure or recruiting other regulatory factors, they create favorable conditions for subsequent TF binding. (56, 57). On the other hand, TFs can also exploit the dynamic unwrapping of nucleosomal DNA, promoting local accessibility by competing with nucleosomes for DNA occupancy—a process that may lead to nucleosome-mediated binding cooperativity (58). Recently, SMF analysis has provided a novel approach for dissecting the dynamic interactions between TFs and nucleosomes. SMF was used to quantitatively analyze occupancy relationships between TFs and nucleosomes, revealing a regulatory mechanism in which TFs recruit cofactors to reduce nucleosome stability and enhance binding cooperativity (59). Additionally, the DNA deaminase-based technique known as FOODIE can identify TF footprints in promoter regions, as well as the nucleosome footprints flanking them, thereby uncovering the protein occupancy landscape of local chromatin (16, 19). Our work has developed a technology suitable for plant applications that offers single-base resolution, is straightforward to use, is cost-effective, and is adaptable in multiple ways. It still has certain limitations regarding nucleosome positioning and the analysis of long-range chromatin architecture. By integrating the advantages of long-read, single-molecule chromatin analysis techniques—such as Fiber-seq—it may become possible to simultaneously resolve chromatin accessibility, TF occupancy and co-occupancy, and nucleosome positioning on individual long DNA molecules (13). This would provide deeper insights into the organizational features of *cis*-regulatory elements in plants from the perspective of single-molecule biology, as well as the complex interplay between TFs and chromatin.

A wealth of high-throughput TF binding maps has been accumulated in the field of plant biology by ChIP-Seq and DNA affinity purification sequencing (DAP-Seq). As an example, ChIP-seq was also used to analyze the dynamic binding characteristics of dozens of TFs in transgenic lines and their associated transcriptional regulatory networks during ABA-mediated stress responses (60, 61). DAP-seq was established to construct a genome-wide map of TF binding in *Arabidopsis* across hundreds of TFs in intro, revealing each TF’s sequence-binding preferences and its sensitivity to DNA methylation (62). Unlike biomedical research on mice and humans, plant science research seriously lacks high-quality endogenous antibodies for ChIP-seq. Although *Arabidopsis* can partially address this problem by introducing transgenic tags, this approach remains time-consuming, laborious, and difficult to standardize. This is especially true for other plants, particularly crops such as rice, maize, and wheat, which are even more challenging. DAP-seq and ChIP-seq cannot directly resolve *in vivo* TF binding or distinguish multiple TFs. As an important complementary strategy, CAFE-seq offers a novel approach for investigating the precise regulation of endogenous TFs simultaneously, thus serving as a natural complement to DAP-seq and ChIP-seq. While DAP-seq excels at large-scale *in vitro* discovery of binding sites across multiple species and ChIP-seq provides *in vivo* binding anchors for specific TFs, Chip-seq also generates extensive motif data, which is crucial for CAFE-seq and enables high-throughput capture of dynamic footprint changes within endogenous chromatin. Consequently, it enables the refinement of large-scale *in vitro* “cistrome” predictions into *in vivo* candidate “footprints”. In recent years, research has integrated single-cell multi-omics (snMultiome) with deep-learning models — such as ChromBPNet and the multi-scale footprinting model PRINT—to account for Tn5 transposase cleavage bias, thereby enabling prediction of TF footprints and large-scale nucleosome footprints (7). These approaches align with CAFE-seq ’ s primary objective: directly characterizing the high-resolution organizational grammar of one or two TFs, and even more, in the endogenous plant genome. Combining CAFE-seq with single-cell sequencing technologies holds the promise of resolving the dynamics of TF footprints at a cell-type-specific level. Furthermore, as AI models increasingly gain the capacity to directly predict the binding preferences and target sites of TFs, integrating these predictions with the endogenous footprints captured by CAFE-seq will further enhance CAFE-seq’s potential to decipher *cis*-regulatory mechanisms in plants.

Non-coding genetic variants can influence gene expression and phenotypic variation by altering the chromatin accessibility and TF binding status of CREs (63). Associating chromatin accessibility with population-level genetic variation to identify chromatin accessibility quantitative trait loci (caQTLs) helps reveal the genetic basis of transcriptional regulation and facilitates the identification of potentially functional non-coding variants (64). By performing single-cell chromatin accessibility analysis on 172 maize inbred lines, they identified numerous cell-state-specific caQTLs; by integrating these with genome-wide association study (GWAS) and expression quantitative trait loci (eQTL) data, they demonstrated that the regulatory effects of genetic variants can be cell-state-dependent and linked to complex traits (65). An MNase-defined cistrome-occupancy analysis (MOA-seq) was used to perform haplotype-specific TF footprinting in maize, identifying binding quantitative trait loci (bQTLs) associated with differential occupancy of CREs and revealing that genetic variants affecting TF binding make a significant contribution to the heritability of complex traits (66). Consequently, integrating CAFE-seq with population-level genetic variation data enables dissection of the regulatory effects of non-coding variants at single-base-resolution TF footprints, providing a more robust foundation for screening functional genetic variants and elucidating the genetic mechanisms underlying complex traits.

## Author contributions

L.L. and L.S. developed the experimental protocols and conducted most experiments. G.C. performed the bioinformatic analyses. S.Y. and Z.Z. assisted with experiments. L.L. prepared the figures with assistance from G.C. and Q.X. X.S. prepared the plant materials. Y.Z. and B.W. assisted with data analysis. L.Z. and Z.Q. assisted with enzyme purification. L.S. conceived and designed the project. L.L. drafted the manuscript, and L.S. revised it and supervised the entire project.

---

**Dataset S1.** Quality control metrics for CAFE-seq data

**Dataset S2.** ATAC-seq-defined accessible chromatin regions across 10 samples

**Dataset S3.** Tissue-specific TF occupancy across multiple tissues

**Dataset S4.** Gene sets used for GO enrichment analysis of tissue-specific TF occupancy

**Dataset S5.** Differentially expressed genes identified by RNA-seq

**Dataset S6.** Gene sets used for GO enrichment analysis of heat shock-specific TF occupancy

**Dataset S7.** Differential TF co-occupancy and associated gene expression changes

**Dataset S8.** *De novo* identified motifs

**Dataset S9.** Publicly available datasets used in this study

**Dataset S10.** Reagents and catalog numbers

