## Supplementary Figure for "Single-base mapping of occupancy and cooperativity across plant transcription factor families using deaminase-based CAFE-seq"

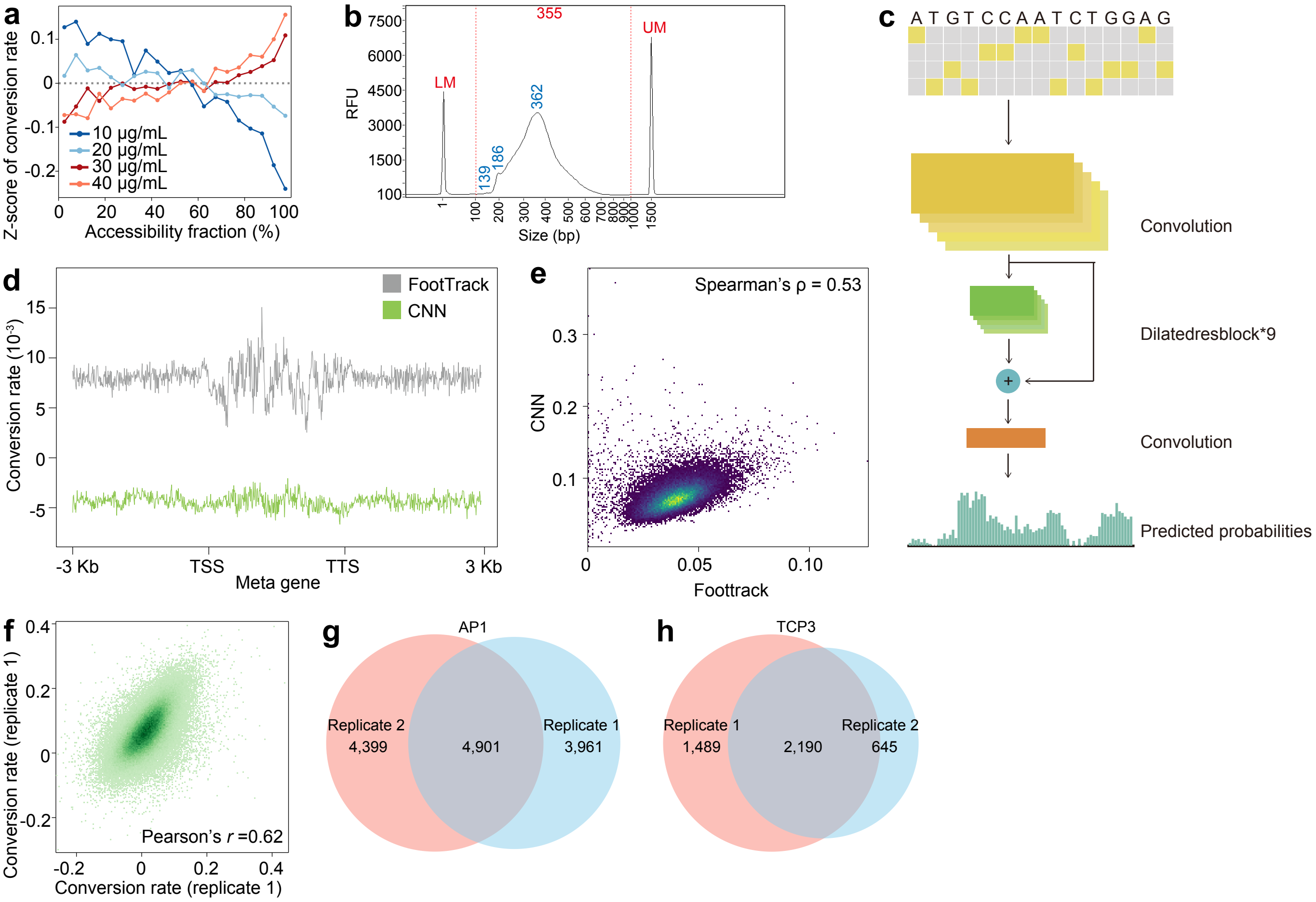


**Supplementary Fig. 1. Testing of enzyme preference and sample repeatability.** (a) Line graph illustrating changes in mutation rates as a function of chromatin accessibility, following treatment with varying concentrations of DddX. (b) CAFE-seq library fragment size. (c) Use convolutional neural network (CNN) model to deprefer DddX enzyme preference process. (d) Metagene plot comparing the performance of different models for correcting deaminase sequence bias. (e) Correlation of CNN and FootTrack deenzyme preference results. (f) Assessment of reproducibility between two biological replicates using CAFE-seq data from 7-day-old *Arabidopsis* seedlings, evaluated via Pearson correlation coefficients. (g) Venn plot showing the difference in the number of AP1 binding sites detected between two biological replicates. (h) Venn plot showing the difference in the number of TCP3 binding sites detected between two biological replicates.

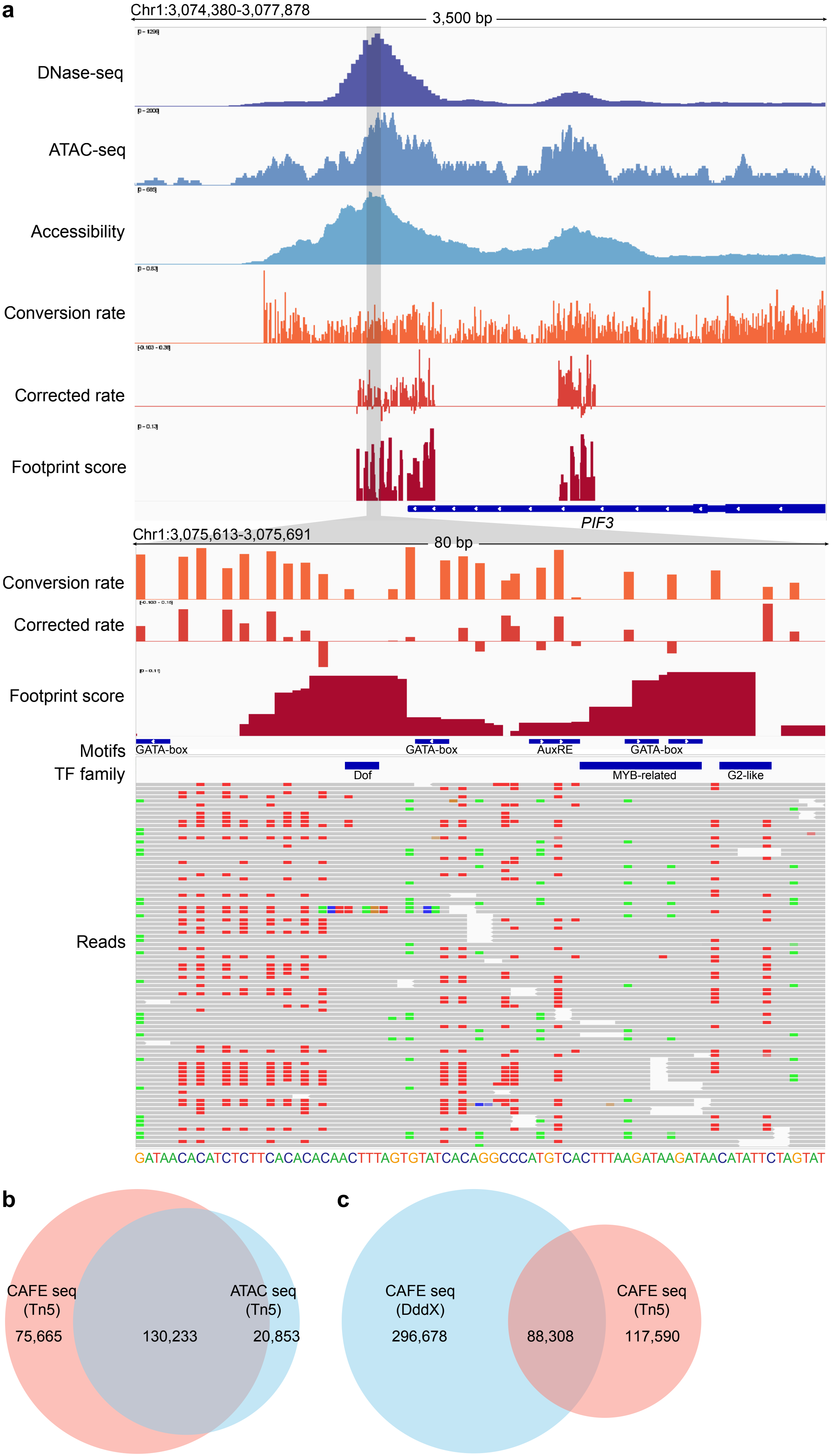

a
Chr1:3,074,380-3,077,878
3,500 bp
DNase-seq
[0 - 1296]
ATAC-seq
[0 - 2000]
Accessibility
[0 - 685]
Conversion rate
[0 - 0.83]
Corrected rate
[-0.103 - 0.38]
Footprint score
[0 - 0.13]
PIF3
Chr1:3,075,613-3,075,691
80 bp
Conversion rate
Corrected rate
[-0.103 - 0.15]
Footprint score
[0 - 0.11]
Motifs
GATA-box
GATA-box
AuxRE
GATA-box
TF family
Dof
MYB-related
G2-like
Reads
GATAACACATCTCTTCACACACAACTTTAGTGTATCACAGGCCCATGTCACTTTAAGATAAGATAACATATTCTAGTAT
b
CAFE seq (Tn5)
75,665
130,233
ATAC seq (Tn5)
20,853
c
CAFE seq (DddX)
296,678
88,308
CAFE seq (Tn5)
117,590

**Supplementary Fig. 2. Screenshots of CAFE-seq results.** (a) Multi-omics profile at the *PIF3* locus, displaying data from DNase-seq, ATAC-seq, and CAFE-seq—including accessibility, conversion rate, corrected conversion rate, footprint score, and motif. Red (C-to-T) and green (G-to-A) mutations visible on the raw sequencing reads. The magnified region is highlighted in gray. (b) Overlap of open regions detected by ATAC-seq and CAFE-seq. (c) Overlap between footprints detected by CAFE-seq and open regions detected by CAFE-seq.

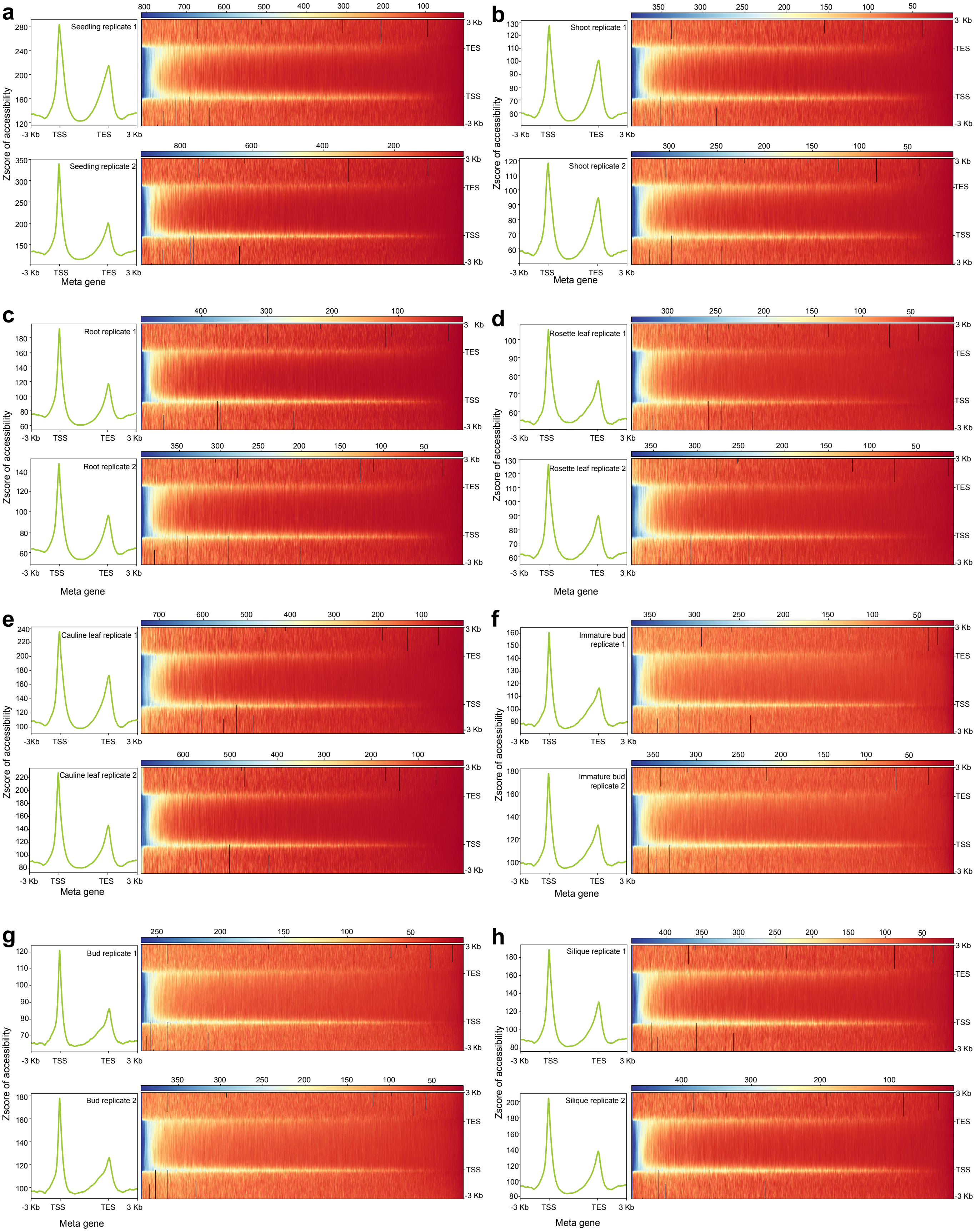


**Supplementary Fig. 3. Distribution patterns of CAFE-seq datasets across multiple tissues.** (a–h) Genomic distribution patterns and corresponding heatmaps of CAFE-seq coverage for seedling, shoot, root, rosette, cauline leaf, immature bud, bud, and silique, including two biological replicates for each tissue.

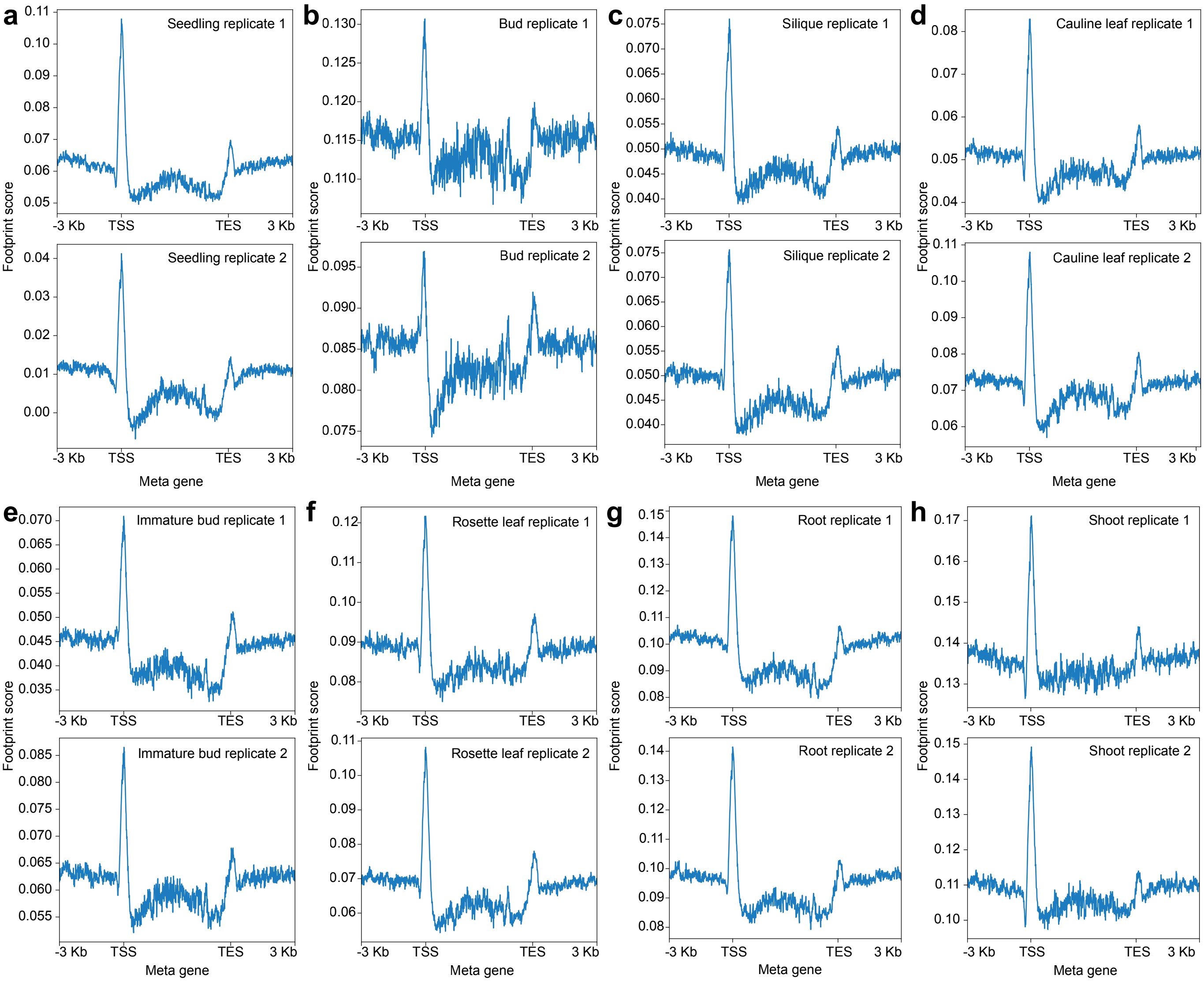



**Supplementary Fig. 4. Distribution patterns of CAFE-seq footprint scores across multiple tissues.** (a–h) Genomic distribution patterns and corresponding heatmaps of CAFE-seq footprint scores for seedling, shoot, root, rosette, cauline leaf, immature bud, bud, and silique, including two biological replicates for each tissue.

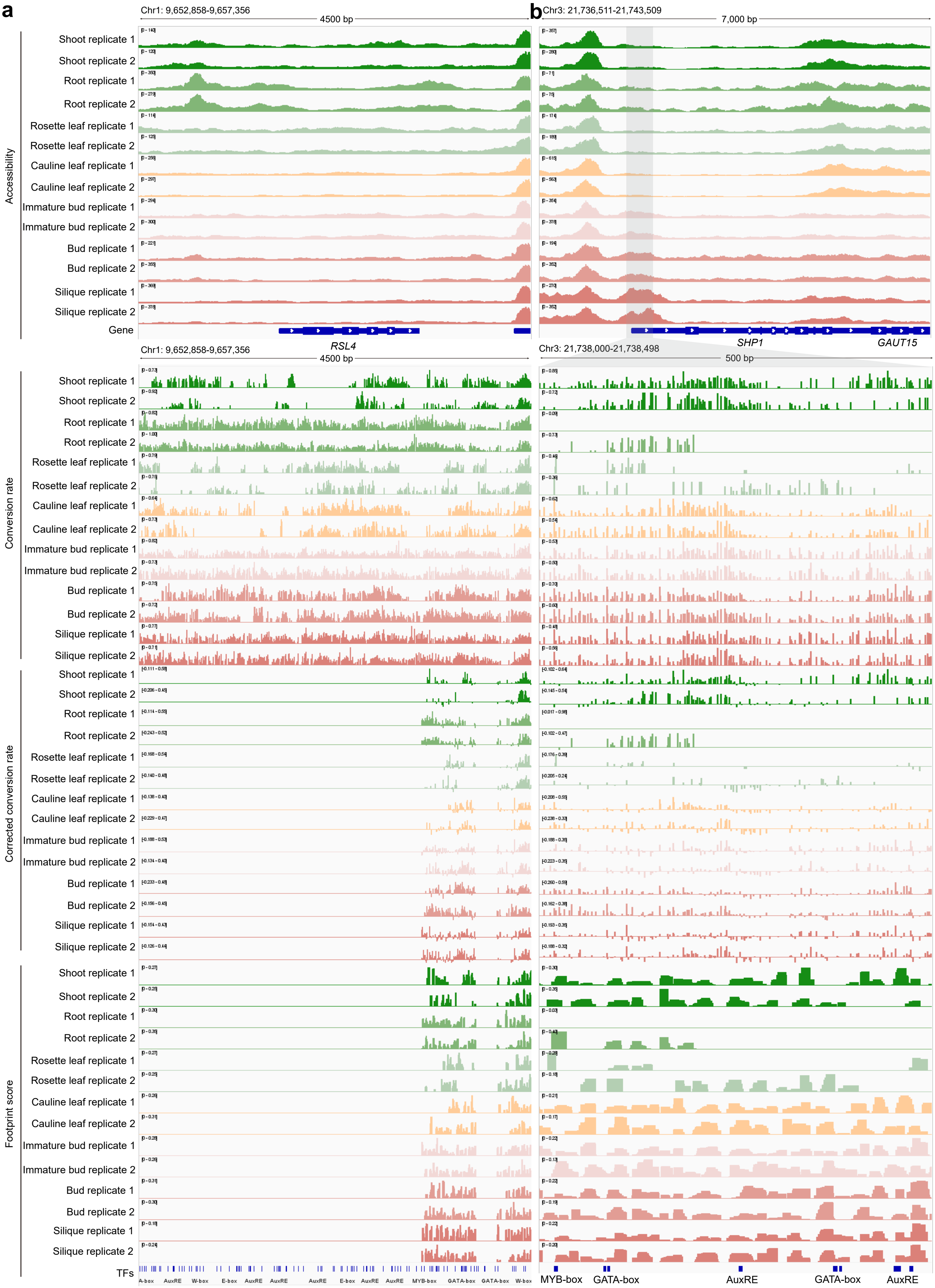


**Supplementary Fig. 5. Single-locus visualization of CAFE-seq data across multiple tissues.** (a-b) Multi-omics profiles at the *RSL4* and *SHP1* loci. Shown are the accessibility, conversion rate, corrected conversion rate, footprint score, and motif—derived from CAFE-seq data—across various tissues (shoot, root, rosette, cauline leaf, immature bud, bud, and silique), each with two biological replicates. Also indicated are the predicted binding sites for TFs. The magnified regions are highlighted in gray.

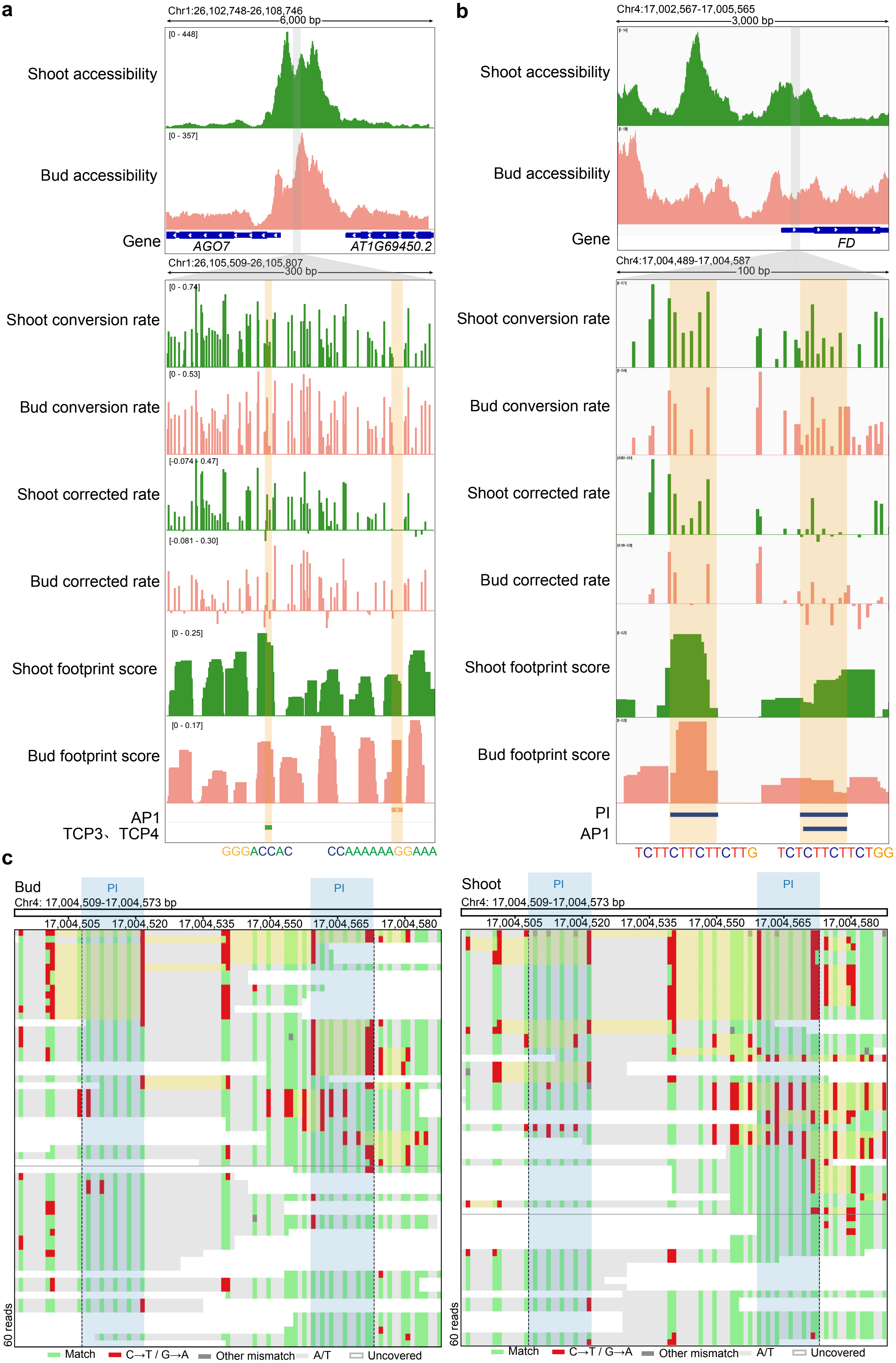

a
Chr1:26,102,748-26,108,746
6,000 bp
Shoot accessibility
[0 - 448]
Bud accessibility
[0 - 357]
Gene
AGO7
AT1G69450.2
Chr1:26,105,509-26,105,807
300 bp
Shoot conversion rate
[0 - 0.74]
Bud conversion rate
[0 - 0.53]
Shoot corrected rate
[-0.074 - 0.47]
Bud corrected rate
[-0.081 - 0.30]
Shoot footprint score
[0 - 0.25]
Bud footprint score
[0 - 0.17]
AP1
TCP3、TCP4
GGGACCAC
CCAAAAAAGGAAA
b
Chr4:17,002,567-17,005,565
3,000 bp
Shoot accessibility
[0 - 141]
Bud accessibility
[0 - 139]
Gene
FD
Chr4:17,004,489-17,004,587
100 bp
Shoot conversion rate
[0 - 0.71]
Bud conversion rate
[0 - 0.54]
Shoot corrected rate
[-0.063 - 0.61]
Bud corrected rate
[-0.159 - 0.35]
Shoot footprint score
[0 - 0.27]
Bud footprint score
[0 - 0.23]
PI
AP1
TCTTCTTCTTCTTG
TCTCTTCTTCTGG
c
Bud
PI
PI
Chr4: 17,004,509-17,004,573 bp
17,004,505
17,004,520
17,004,535
17,004,550
17,004,565
17,004,580
60 reads
Match
C→T / G→A
Other mismatch
A/T
Uncovered
Shoot
PI
PI
Chr4: 17,004,509-17,004,573 bp
17,004,505
17,004,520
17,004,535
17,004,550
17,004,565
17,004,580
60 reads
Match
C→T / G→A
Other mismatch
A/T
Uncovered

**Supplementary Fig. 6. Cooperative regulation by TFs across multiple tissues.** (a-b) Multi-omics landscape of the *AGO7* (a) and *FD* (b) loci. Shown are the accessibility, conversion rate, corrected conversion rate, footprint score, and motif from CAFE-seq data. Enlarged regions are highlighted in gray, and potential TF binding sites are marked in yellow. (c) FootCharter plot displaying mutations in raw reads at the *FD* locus. Gray indicates read coverage; green represents C/G bases; red indicates mutated C/G bases; yellow denotes footprint regions.

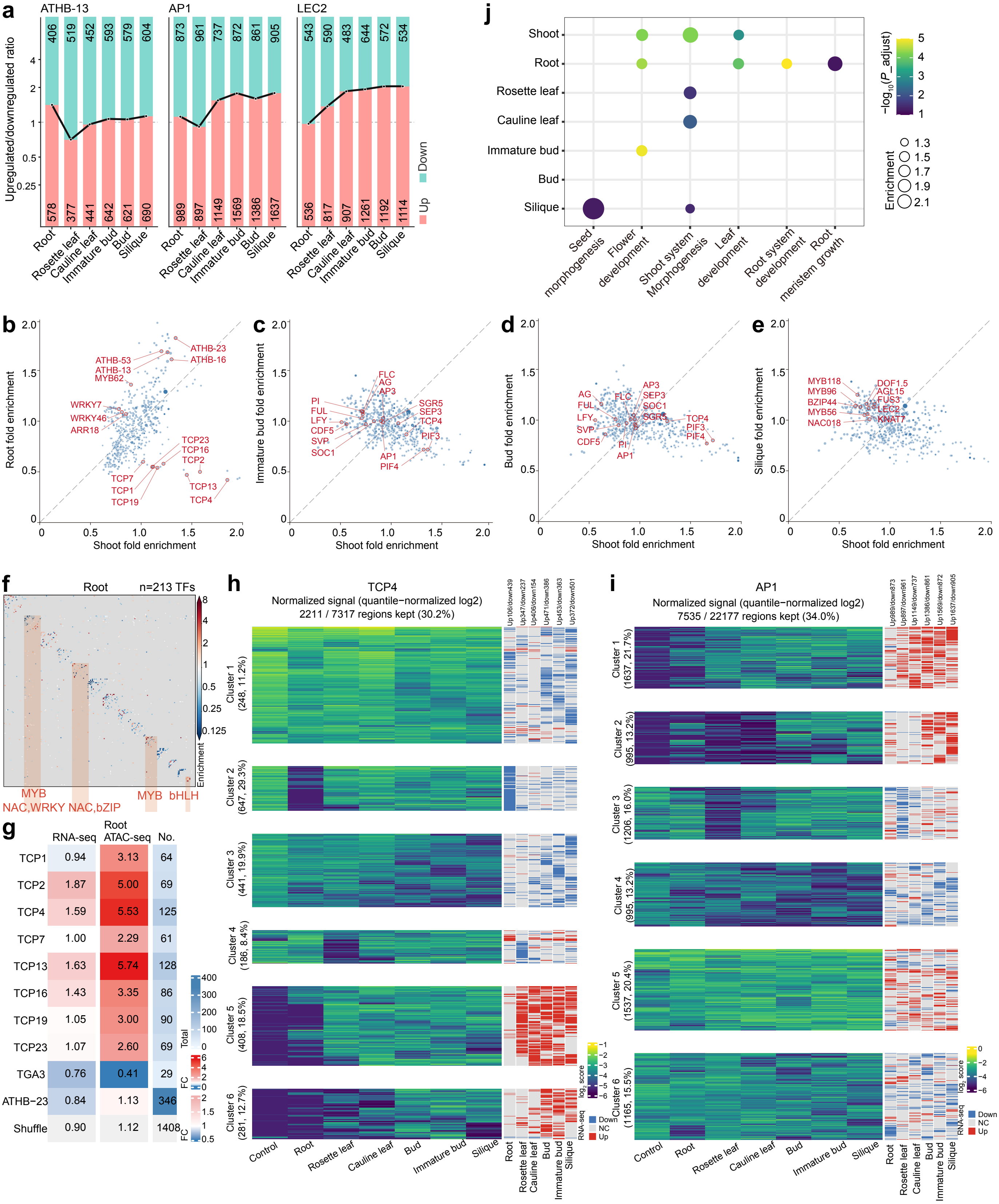


**Supplementary Fig. 7. Differential regulation by TFs across multiple tissues.** (a) Number and proportion of up- or down-regulated footprint scores for ATHB-13, AP1, and LEC2 across different tissues. (b-e) Enrichment results for TFs in roots, immature buds, buds, and siliques. (f) Transcriptional differences between TF pairs in roots and shoots. (g) Counts of TFs from the TCP (TCP1, TCP2, TCP4, TCP7, TCP13, TCP16, TCP19, TCP23), bZIP (TGA3), and HD-ZIP (ATHB-23) families in roots, along with their up- or down-regulation status based on RNA-seq and ATAC-seq data. (h-i) Clustering and variation of footprint scores for TFs TCP4 and AP1 across different tissues, alongside the number and up-/down-regulation status of their associated genes (based on RNA-seq). (j) Functional enrichment of genes associated with tissue-specific TFs.

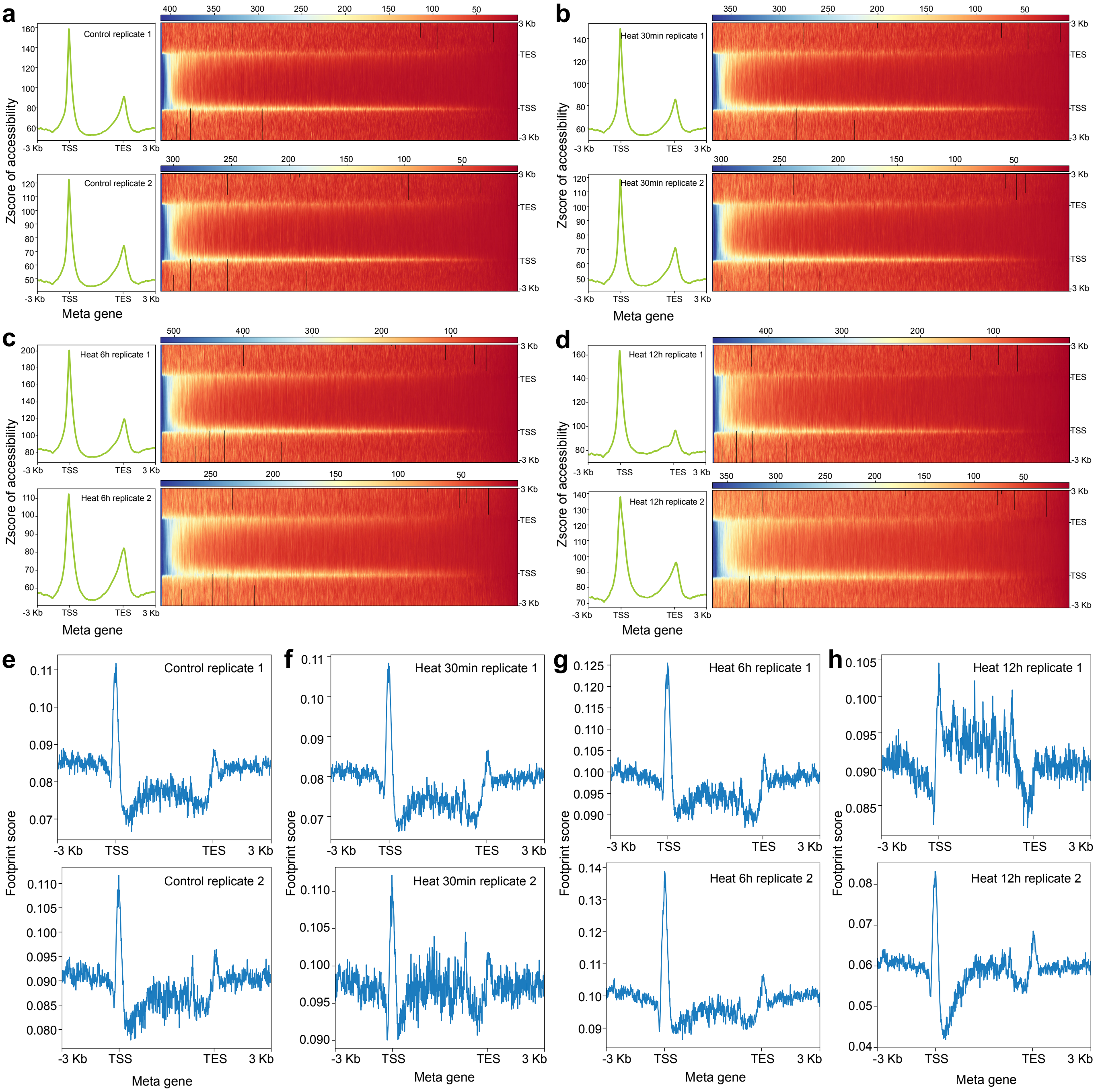



**Supplementary Fig. 8. Genomic distribution patterns of CAFE-seq coverage and footprint scores under heat stress.** (a–d) Genomic distribution patterns and corresponding heatmaps of CAFE-seq coverage for the control, 30-min heat stress, 6-h heat stress, and 12-h heat stress conditions, including two biological replicates for each. (e–h) Genomic distribution patterns and corresponding heatmaps of CAFE-seq footprint scores for the control, 30-min heat stress, 6-h heat stress, and 12-h heat stress conditions, including two biological replicates for each.

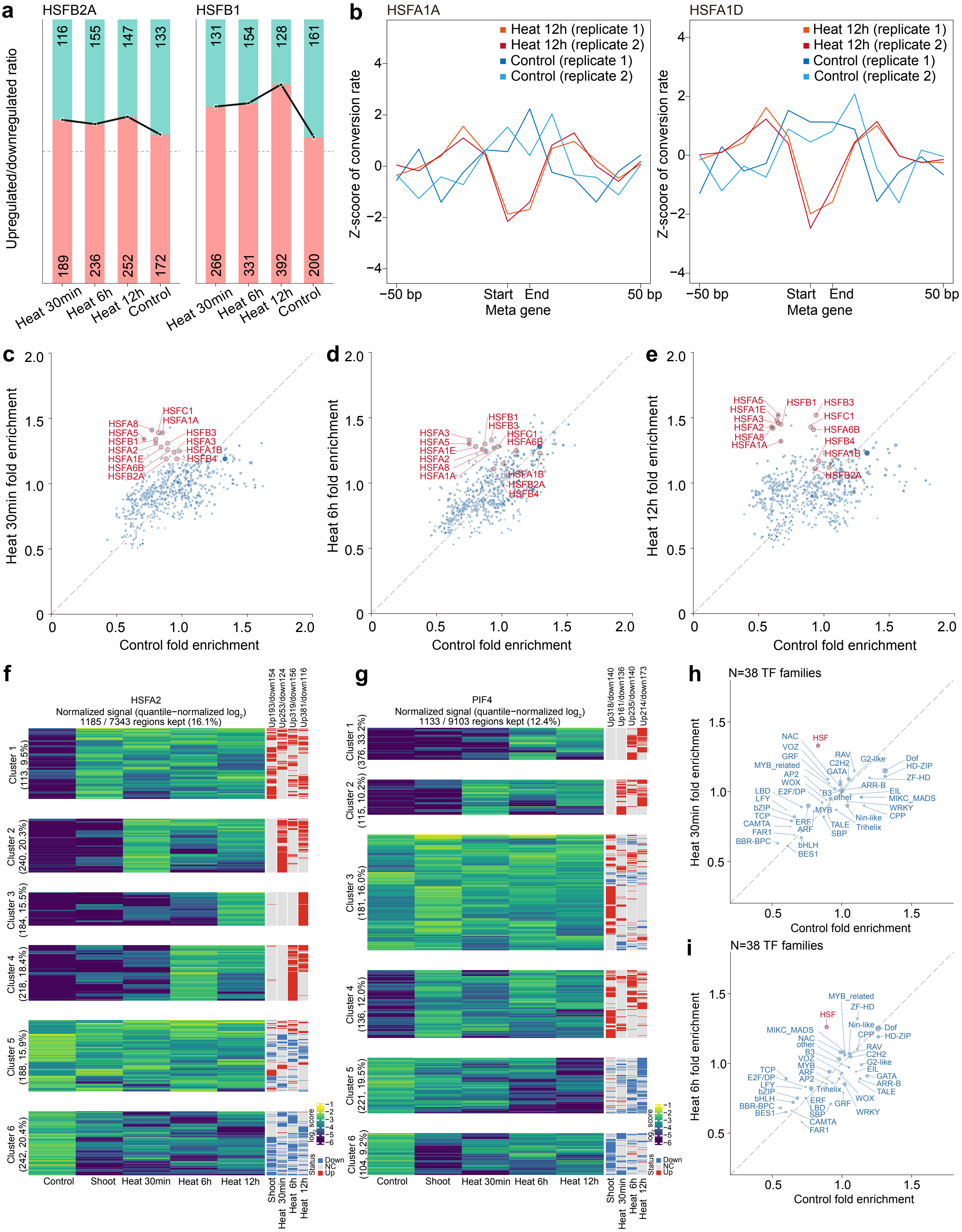


**Supplementary Fig. 9. Differential binding responses of TFs to heat stress.** (a) Number and proportion of up- or down-regulated TFs (based on footprint scores) following exposure to different heat stress gradients. (b) Genome-wide distribution of footprint scores for TCP4 and PI in immature buds and shoots. (c-e) Enrichment results for TFs after 30 min, 6 h, and 12 h of heat stress. (f-g) Changes and clustering of footprint scores for HSFA2 and PIF4 under various heat stress conditions, alongside the number and expression status (up or down regulated) of associated genes as determined by RNA-seq. (h-i) Differential enrichment of TF families after 6 h and 12 h of heat stress.

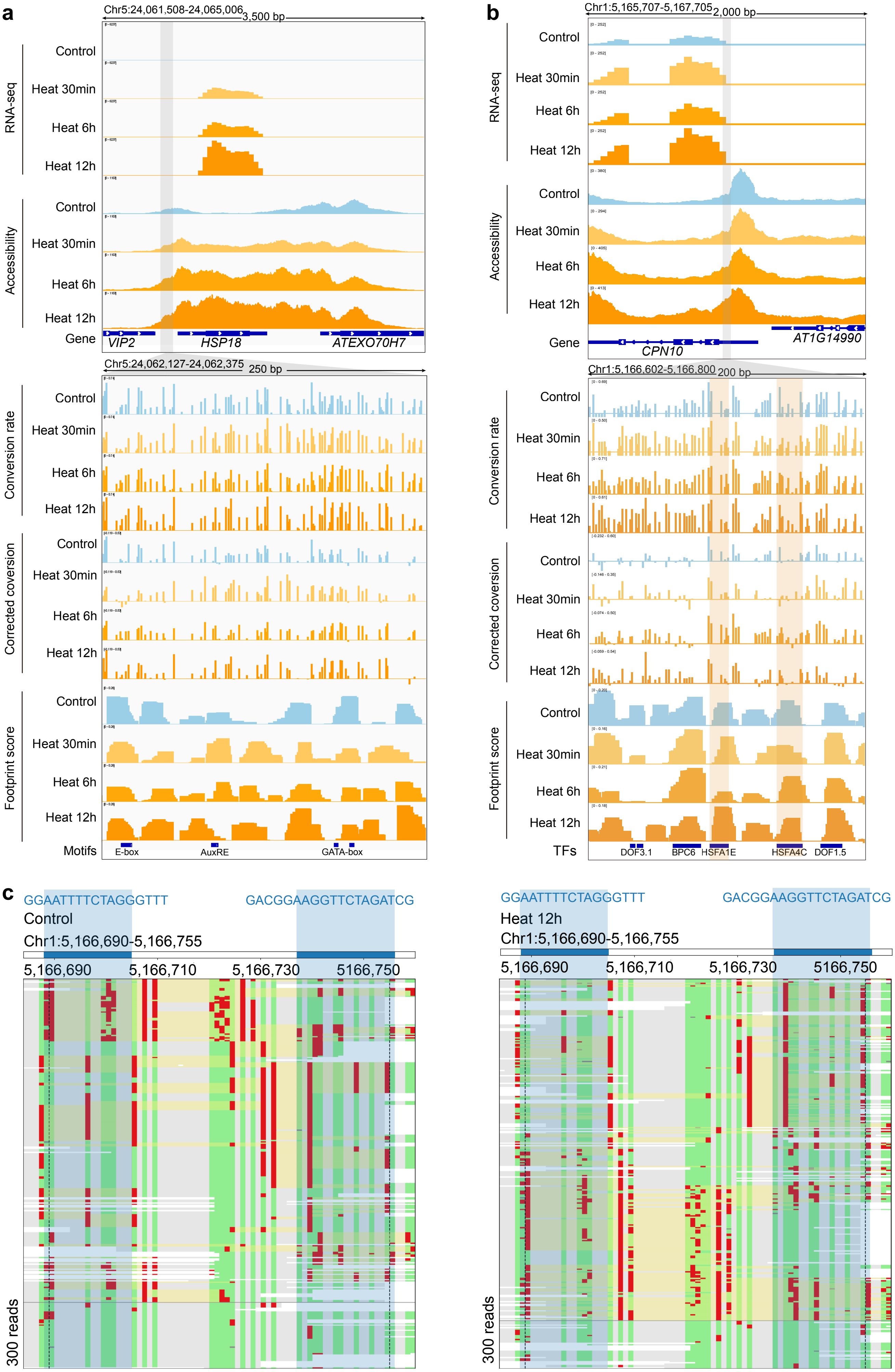

a
Chr5:24,061,508-24,065,006
3,500 bp
RNA-seq
Control [0 - 6237]
Heat 30min [0 - 6237]
Heat 6h [0 - 6237]
Heat 12h [0 - 6237]
Accessibility
Control [0 - 1103]
Heat 30min [0 - 1103]
Heat 6h [0 - 1103]
Heat 12h [0 - 1103]
Gene
VIP2
HSP18
ATEXO70H7
Chr5:24,062,127-24,062,375
250 bp
Conversion rate
Control [0 - 0.74]
Heat 30min [0 - 0.74]
Heat 6h [0 - 0.74]
Heat 12h [0 - 0.74]
Corrected coversion
Control [-0.119 - 0.53]
Heat 30min [-0.119 - 0.53]
Heat 6h [-0.119 - 0.53]
Heat 12h [-0.119 - 0.53]
Footprint score
Control [0 - 0.26]
Heat 30min [0 - 0.26]
Heat 6h [0 - 0.26]
Heat 12h [0 - 0.26]
Motifs
E-box
AuxRE
GATA-box
b
Chr1:5,165,707-5,167,705
2,000 bp
RNA-seq
Control [0 - 252]
Heat 30min [0 - 252]
Heat 6h [0 - 252]
Heat 12h [0 - 252]
Accessibility
Control [0 - 380]
Heat 30min [0 - 294]
Heat 6h [0 - 405]
Heat 12h [0 - 413]
Gene
CPN10
AT1G14990
Chr1:5,166,602-5,166,800
200 bp
Conversion rate
Control [0 - 0.69]
Heat 30min [0 - 0.50]
Heat 6h [0 - 0.71]
Heat 12h [0 - 0.61]
Corrected coversion
Control [-0.232 - 0.60]
Heat 30min [-0.146 - 0.35]
Heat 6h [-0.074 - 0.50]
Heat 12h [-0.059 - 0.54]
Footprint score
Control [0 - 0.20]
Heat 30min [0 - 0.16]
Heat 6h [0 - 0.21]
Heat 12h [0 - 0.18]
TFs
DOF3.1
BPC6
HSFA1E
HSFA4C
DOF1.5
c
GGAATTTTCTAGGGTTT
GACGGAAGGTTCTAGATCG
Control
Chr1:5,166,690-5,166,755
5,166,690
5,166,710
5,166,730
5166,750
300 reads
GGAATTTTCTAGGGTTT
GACGGAAGGTTCTAGATCG
Heat 12h
Chr1:5,166,690-5,166,755
5,166,690
5,166,710
5,166,730
5166,750
300 reads

**Supplementary Fig. 10. Cooperative Regulation by TFs in the Heat Shock Response.** (a-b) Multi-omics landscape at the *HSP18.1* (a) and *CPN10* (b) locus, showing RNA-seq data, as well as CAFE-seq-derived accessibility, conversion rate, corrected conversion rate, footprint scores, and motif, alongside predicted TF binding sites. The magnified region is shaded in gray, and potential TF binding sites are marked in yellow. (c) FootCharter plot illustrating mutations in raw reads at the CPN10 locus. Gray indicates read coverage; green represents C/G bases; red indicates mutated C/G bases; yellow denotes the footprint region; and blue highlights regions with potential TF binding.

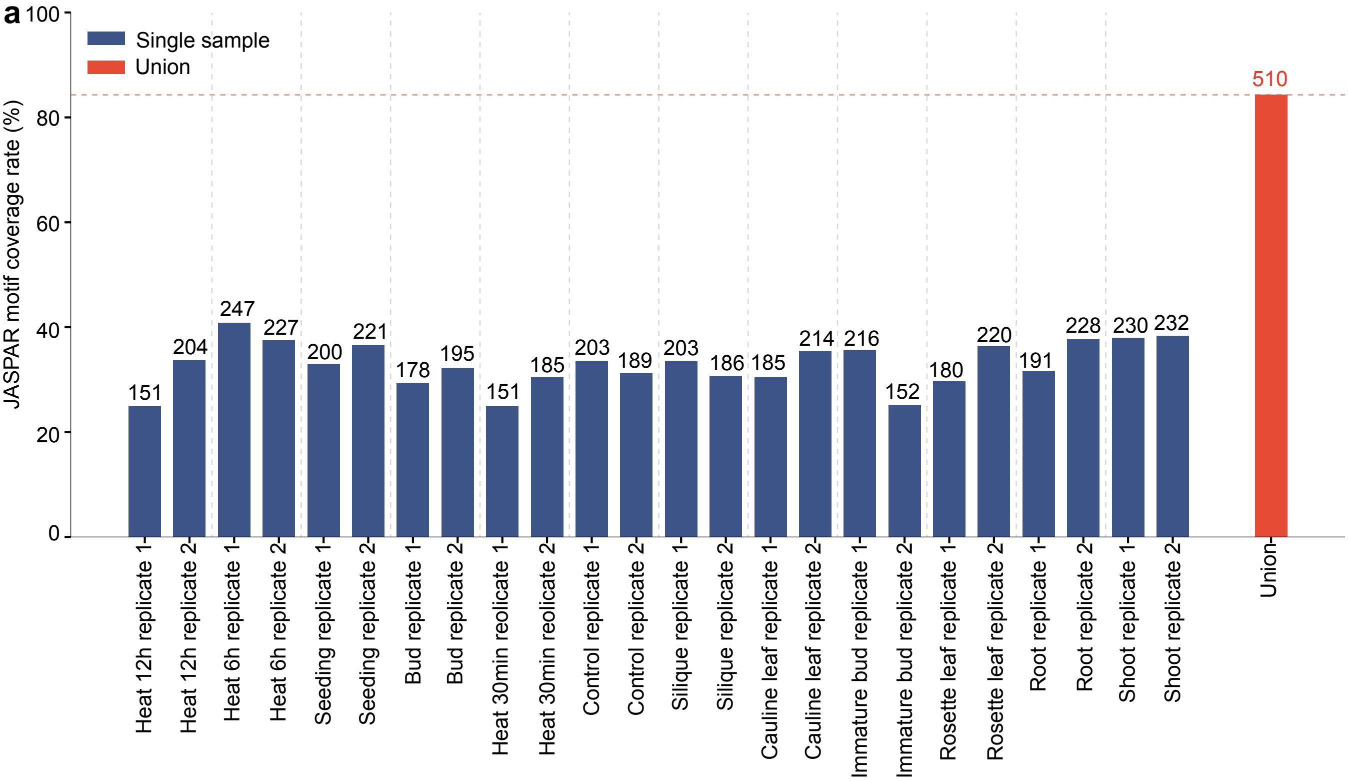


**Supplementary Fig. 11. Statistics of *de novo* motifs already present in the JASPAR database.** (a) Bar chart showing the number of motifs identified in each of the 24 samples that are already documented in the JASPAR database, as well as the total cumulative count.
